# Comparative genomics of five *Tetrastigma* species provides insights into genomic variation associated with *Rafflesia speciosa* host status

**DOI:** 10.64898/2026.12.09.772619

**Authors:** Marco Bürger, Charmaine Fay Soco, Adhityo Wicaksono, Susan Pell, Jeanmaire Molina

## Abstract

*Tetrastigma* (Vitaceae) is the exclusive host genus of the endoparasitic Rafflesiaceae, yet only a subset of Tetrastigma taxa are known to support *Rafflesia* infection, and the genomic basis of this host specificity remains poorly understood. We generated and compared genome assemblies for five *Tetrastigma* taxa comprising two documented *Rafflesia speciosa* hosts (*T. harmandii and T. magnum*) and three taxa or accessions in which infection has not been documented (*T. aff. loheri, T. cf. scariosum,* and *T. voinierianum*). Assembly sizes ranged from approximately 1.54 to 2.46 Gb, with substantial variation in predicted gene content but consistently high BUSCO completeness. Pairwise genome comparisons revealed extensive sequence-level conservation, while BUSCO sharing indicated a highly conserved core gene complement across all five taxa. Neither broad genome architecture nor conserved BUSCO content showed an obvious pattern corresponding to documented host status. In contrast, orthogroup comparisons identified candidate functional differences between documented hosts and putative non-hosts. Ortholog groups restricted to the two documented hosts included genes annotated with functions related to carbon and energy metabolism, redox regulation, membrane-associated processes, and protein turnover, whereas ortholog groups shared among the putative non-hosts included genes annotated with glycosylation, secondary metabolism, cell-wall modification, and defense-related signaling. These differences involve specific ortholog groups rather than the presence or absence of these broad functional categories, which occur across all five genomes. These patterns are consistent with the hypothesis that *Rafflesia speciosa* compatibility depends on relatively fine-scale differences in metabolic and defense-related pathways rather than large-scale genomic divergence. Because the comparison includes only five taxa and host status is observational for several lineages, these associations should be considered candidate genomic correlates rather than demonstrated determinants of susceptibility or resistance. The genomic resources presented here provide a comparative framework for future functional, transcriptomic, metabolomic, and experimental studies of *Rafflesia-Tetrastigma* compatibility.

## Introduction

*Tetrastigma* (Vitaceae), a genus of woody vines spanning tropical Asia to Australia, is best known as the exclusive host of Rafflesiaceae (*Rafflesia, Sapria*, *Rhizanthes*). The genus *Tetrastigma* comprises approximately 90-100 species distributed across tropical and subtropical Asia, from India to China, Southeast Asia, and parts of Australia (Wen et al. 2018; Zhang et al. 2015). *Rafflesia* and *Sapria* represent some of the most extreme examples of plant parasitism, having lost their chlorophyll, leaves, stems, and roots through evolutionary reduction (Nikolov et al. 2013; Xi et al. 2013). The host-parasite relationship between *Tetrastigma* and these holoparasites is a key model for studying plant-plant interactions, including horizontal gene transfer (Davis and Wurdack 2004; Xi et al. 2012).

Although most *Tetrastigma* species appear not to support *Rafflesia* infection, susceptibility is restricted to a relatively small subset of taxa, including *T. harmandii* Planch. and *T. magnum* Merr. Host use also varies geographically and can be difficult to interpret in an evolutionary context because susceptible species may occur alongside closely related congeners in which infection has never been documented (Pelser et al. 2016). In the Philippines, *Rafflesia speciosa* Barcelona & Fernando, endemic to Negros and Panay Islands, has been reported from *T. magnum* and *T. harmandii* (Barcelona et al. 2009; Pelser et al. 2016), whereas sympatric *T. scariosum* (Blume) Planch. and *T. loheri* Gagnep. have not been observed to support *R. speciosa*. The red-stemmed *T. aff. loheri* examined here represents a morphologically distinctive Philippine lineage allied with *T. loheri* (Obico et al. 2021). Although *T. loheri* has been reported as a host of several Philippine *Rafflesia* species (Pelser et al. 2016), *R. speciosa* has not yet been documented in *T. loheri* (Pelser et al. 2016; J.M. Molina, pers. obs.). Recent integrative metagenomic and metabolomic studies suggest that compatibility may reflect physiological as well as ecological differences among *Tetrastigma* lineages: susceptible hosts harbor distinct bacterial communities and metabolites that may facilitate infection, whereas putative non-hosts such as *T. voinierianum* (Sallier) Pierre ex Gagnep. may be less permissive because of differences in their microbiomes and/or defense-associated or allelopathic metabolites (Molina et al. 2025).

Interpretation of these host associations is further complicated by persistent taxonomic uncertainty within *Tetrastigma*. *Tetrastigma* cf. *scariosum* sensu Pelser et al. (2015) has not been observed to host *Rafflesia* in the Philippines (Pelser et al. 2015; J.M. Molina, pers. obs.), yet *T. scariosum* has been reported as the host of *R. patma* in cultivation at Bogor Botanic Gardens (Mursidawati et al. 2015). A later anatomical study identified the *R. patma* Blume host as *T. leucostaphylum* (Dennst.) Alston (Mursidawati et al. 2019), although it remains unclear whether this represents an additional host species or a redetermination of material previously identified as *T. scariosum*.

Such examples highlight a broader systematic problem: species identification in *Tetrastigma*, including among taxa reported as hosts of Rafflesiaceae, is complicated by extensive morphological variation, homoplasy, unresolved species complexes, and a history of nomenclatural reinterpretation and misidentification (Chen et al. 2011; Veldkamp 2009; Habib et al. 2017; Habib et al. 2018; Rahayu et al. 2018; Obico et al. 2021). A comprehensive taxonomic revision of *Tetrastigma*, supported by densely sampled molecular phylogenetic data and explicit mapping of confirmed *Rafflesia* host and non-host records, will therefore be essential for determining whether susceptibility is phylogenetically conserved and for reconstructing the evolutionary history of host specificity in the *Rafflesia-Tetrastigma* association.

Conservation of Rafflesiaceae increasingly depends on understanding the biological requirements of their *Tetrastigma* hosts, particularly because many *Rafflesia* species are endangered or critically endangered as a result of habitat loss across Southeast Asia (Malabrigo et al. 2023). This conservation urgency has spurred efforts toward ex situ propagation (Mursidawati et al. 2015; Molina et al. 2017; Molina et al. 2026b), but progress and applicability in situ remains limited by major gaps in our understanding of host-parasite compatibility. Genomic characterization of *Tetrastigma* species could inform conservation strategies by clarifying the genetic and metabolic requirements for parasitism. In addition, genomic studies of *Tetrastigma* are critical for understanding the evolutionary dynamics of this parasitism. An analysis of the *Tetrastigma hemsleyanum* Diels & Gilg genome has been published (Zhu et al. 2023) but although a GenBank record exists, the assembly and annotation themselves were never released; this species could therefore not be included in our comparative and phylogenetic analyses. While candidate genes linked to host-parasite recognition and defense have been identified in *Sapria himalayana* Griff. (Cai et al. 2021), comparative genomic analyses of host and non-host species are not available.

We present a comparative genomic analysis of five *Tetrastigma* species, including two documented hosts of *Rafflesia speciosa* (*T. harmandii* and *T. magnum*) and three putative non-hosts (*T. scariosum*, *T. voinierianum*, and *T.* aff. *loheri*). Four of these taxa occur sympatrically in Miagao, Iloilo, Philippines, providing a geographically controlled comparison of congeners that differ in their observed association with *Rafflesia speciosa*. *Tetrastigma voinierianum* was included as an additional putative non-host for broader genomic comparison. We examine genome size variation, gene content, genome-wide sequence conservation, duplication patterns, and functional enrichment to identify candidate genomic features associated with *Rafflesia speciosa* host status.

## Results

### *Tetrastigma* genomes differ in size and number of protein-coding genes

We sequenced the genomes of *T. harmandii*, *T.* aff. *loheri*, *T. magnum*, *T. scariosum*, and *T. voinierianum* (Table 1). Our new assemblies show high contiguity, with contig N50 values ranging from 22.3 Mb (*T. voinierianum*) to 75.3 Mb (*T. magnum*). *T. magnum*’s assembly comprises 317 contigs, while *T. scariosum* has a similar number at 298 contigs. *T. harmandii* and *T.* aff. *loheri* assemblies are more fragmented with 892 and 928 contigs, respectively, with *T. voinierianum* having 814 contigs. The assembly sizes varied considerably among the five *Tetrastigma* species, ranging from 1.54 Gb in *T.* aff. *loheri* to 2.46 Gb in *T. voinierianum*, while GC content remained relatively constant across all species (35.39-38.91%). The number of predicted protein-coding genes (CDS) ranged from 38,898 in *T. scariosum* to 56,233 in *T. voinierianum*, with *T. magnum* also showing high numbers (47,190). Interestingly, the number of unique proteins varied more dramatically, with *T. voinierianum* having the highest number (15,989) followed by *T. magnum* (10,136), while *T.* aff. *loheri* and *T. harmandii* showed considerably fewer unique proteins (7,163 and 7,352, respectively) (Table 1).

**Table 1:**
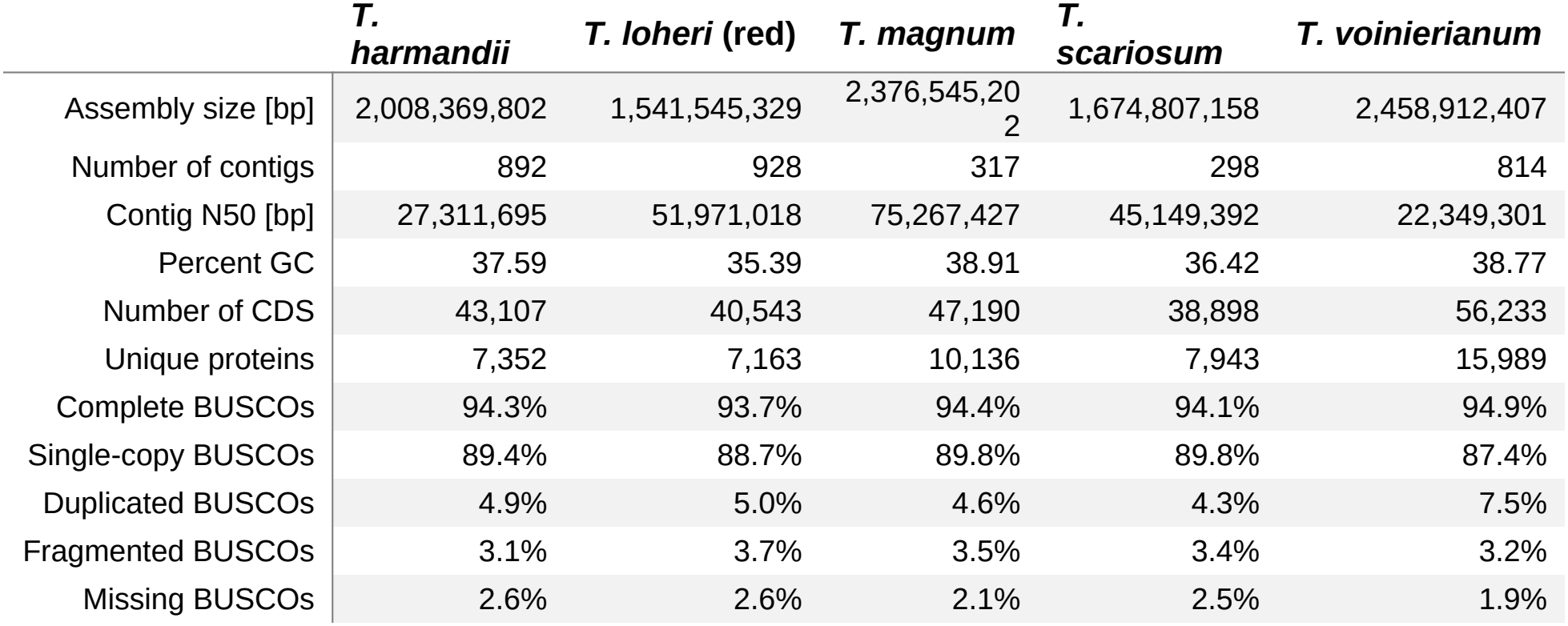
Genome assembly statistics and BUSCO assessment of five *Tetrastigma* species. The table shows assembly size, GC content, predicted genes (CDS), unique proteins (proteins lacking detectable orthologs in all other genomes using the following thresholds: E-value ≤1e-5, ≥25% sequence identity, and ≥50% alignment coverage), and BUSCO completeness metrics. BUSCO analysis was performed using the eudicot dataset (eudicots_odb10) as reference. CDS: coding sequences.

|  | ***T. harmandii*** | ***T. loheri*** **(red)** | ***T. magnum*** | ***T. scariosum*** | ***T. voinierianum*** |
|---|---|---|---|---|---|
| Assembly size [bp] | 2,008,369,802 | 1,541,545,329 | 2,376,545,202 | 1,674,807,158 | 2,458,912,407 |
| Number of contigs | 892 | 928 | 317 | 298 | 814 |
| Contig N50 [bp] | 27,311,695 | 51,971,018 | 75,267,427 | 45,149,392 | 22,349,301 |
| Percent GC | 37.59 | 35.39 | 38.91 | 36.42 | 38.77 |
| Number of CDS | 43,107 | 40,543 | 47,190 | 38,898 | 56,233 |
| Unique proteins | 7,352 | 7,163 | 10,136 | 7,943 | 15,989 |
| Complete BUSCOs | 94.3% | 93.7% | 94.4% | 94.1% | 94.9% |
| Single-copy BUSCOs | 89.4% | 88.7% | 89.8% | 89.8% | 87.4% |
| Duplicated BUSCOs | 4.9% | 5.0% | 4.6% | 4.3% | 7.5% |
| Fragmented BUSCOs | 3.1% | 3.7% | 3.5% | 3.4% | 3.2% |
| Missing BUSCOs | 2.6% | 2.6% | 2.1% | 2.5% | 1.9% |

GenomeScope2 (Ranallo-Benavidez et al. 2020) modeling was consistent with diploid k-mer profiles for all five species, with estimated haploid genome sizes ranging from approximately 805 to 1,106 Mb (Supplementary Figure 1). These haploid estimates were approximately half the corresponding assembly spans in all five species. The k-mer spectra were clean diploid profiles (homozygous peak at twice the heterozygous peak) with low heterozygosity (<1%), so the haploid values are taken as the genome-size estimates; the larger assembly spans are consistent with retention of divergent, largely non-coding haplotype segments in the primary (--primary) assemblies.

### Genome-wide sequence conservation among *Tetrastigma* genomes

Pairwise whole-genome alignment revealed substantial numbers of alignment links among all five *Tetrastigma* genomes, although the number varied considerably among species pairs (Figure 1A). *Tetrastigma voinierianum* showed the highest mean number of alignment links with the other species (71,574), whereas *T. scariosum* showed the lowest mean (46,251). The greatest number of links occurred between *T. harmandii* and *T. voinierianum* (77,051), followed by *T. magnum* and *T. voinierianum* (72,491), *T.* aff. *loheri* and *T. voinierianum* (69,207), and *T. scariosum* and *T. voinierianum* (67,546). Among comparisons not involving *T. voinierianum*, *T. harmandii* and *T.* aff. *loheri* shared 67,199 alignment links, whereas *T.* aff. *loheri* and *T. magnum* shared 55,647. The fewest links were recovered between *T.* aff. *loheri* and *T. scariosum* (37,935) and between *T. magnum* and *T. scariosum* (38,284).

**Figure 1:**
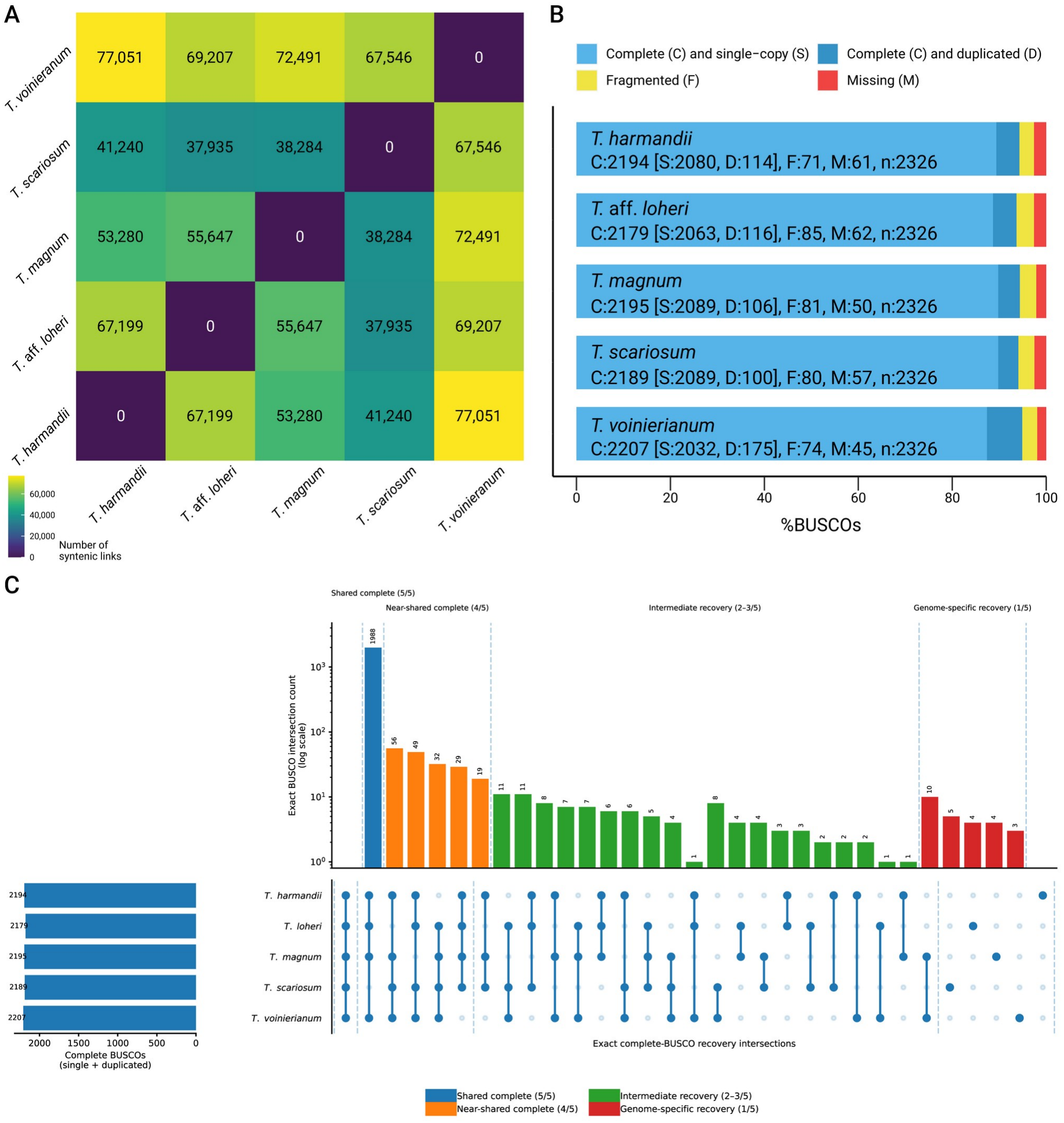
Genome-wide sequence-alignment relationships and BUSCO completeness assessment among five *Tetrastigma* species. **(A)** Heatmap showing the number of alignment links between each pair of *Tetrastigma* species. Color intensity corresponds to the number of alignment links, with yellow indicating the highest number and dark purple indicating the absence of links. Numbers in each cell represent the exact count of identified alignment links between species pairs. **(B)** BUSCO assessment results using the eudicots_odb10 dataset (n=2326). Bars show the proportion of complete single-copy (light blue), complete duplicated (dark blue), fragmented (yellow), and missing (red) BUSCO genes. Text within each bar indicates the exact count for each category. **(C)** UpSet plot reveals the shared BUSCO genes between the genomes, showing the full shared complete BUSCO genes between all five genomes (blue), near-shared or shared only with four genomes (orange), intermediate recovery or just two to three genomes (green), and individual genome-specific recovery (red).

### Genome completeness and BUSCO sharing

BUSCO analysis of the predicted proteomes indicated similarly high annotation completeness among the five species, with complete BUSCOs comprising approximately 93.7-94.9% of the 2,326 orthologs evaluated (Figure 1B). *Tetrastigma voinierianum* had the highest proportion of complete BUSCOs (94.9%) and the highest proportion of duplicated complete BUSCOs (7.5%), compared with approximately 4.3-5.0% duplicated BUSCOs in the other four genomes. Correspondingly, *T. voinierianum* had the lowest proportion of single-copy complete BUSCOs (87.4%).

Comparison of complete-BUSCO intersections showed that 1,988 BUSCOs were recovered in all five genomes (Figure 1C). BUSCOs shared by four of the five species were much less frequent, with individual four-species intersections containing 19-56 BUSCOs. Intersections restricted to two or three species were rarer still, generally comprising 1-11 BUSCOs. Genome-specific complete BUSCOs were uncommon, ranging from three in *T. harmandii* to ten in *T. scariosum*. Overall, the distribution of shared and genome-specific complete BUSCOs showed no obvious pattern corresponding to known *Rafflesia* host status.

### Rooted ortholog-based phylogeny of *Tetrastigma*

Rooting the BUSCO ortholog-based phylogeny with *Vitis vinifera* L. (Vitaceae) as an outgroup fully resolved relationships among the five *Tetrastigma* taxa, with maximal nodal support (100%) at every ingroup node (Figure 2). *Tetrastigma scariosum* was resolved as the earliest-diverging lineage, followed successively by *T.* aff. *loheri* and then *T. voinierianum*, which was recovered as the immediate sister lineage to a clade containing the two documented *Rafflesia* hosts, *T. harmandii* and *T. magnum*. The two hosts were resolved as sister taxa, the most closely related pair of the five species sampled. Because the putative non-hosts do not form a single clade, with *T. voinierianum* more closely related to the host clade than to *T.* aff. *loheri* or *T. scariosum*, host status does not track a single well-supported phylogenetic split (see Discussion).

**Figure 2:**
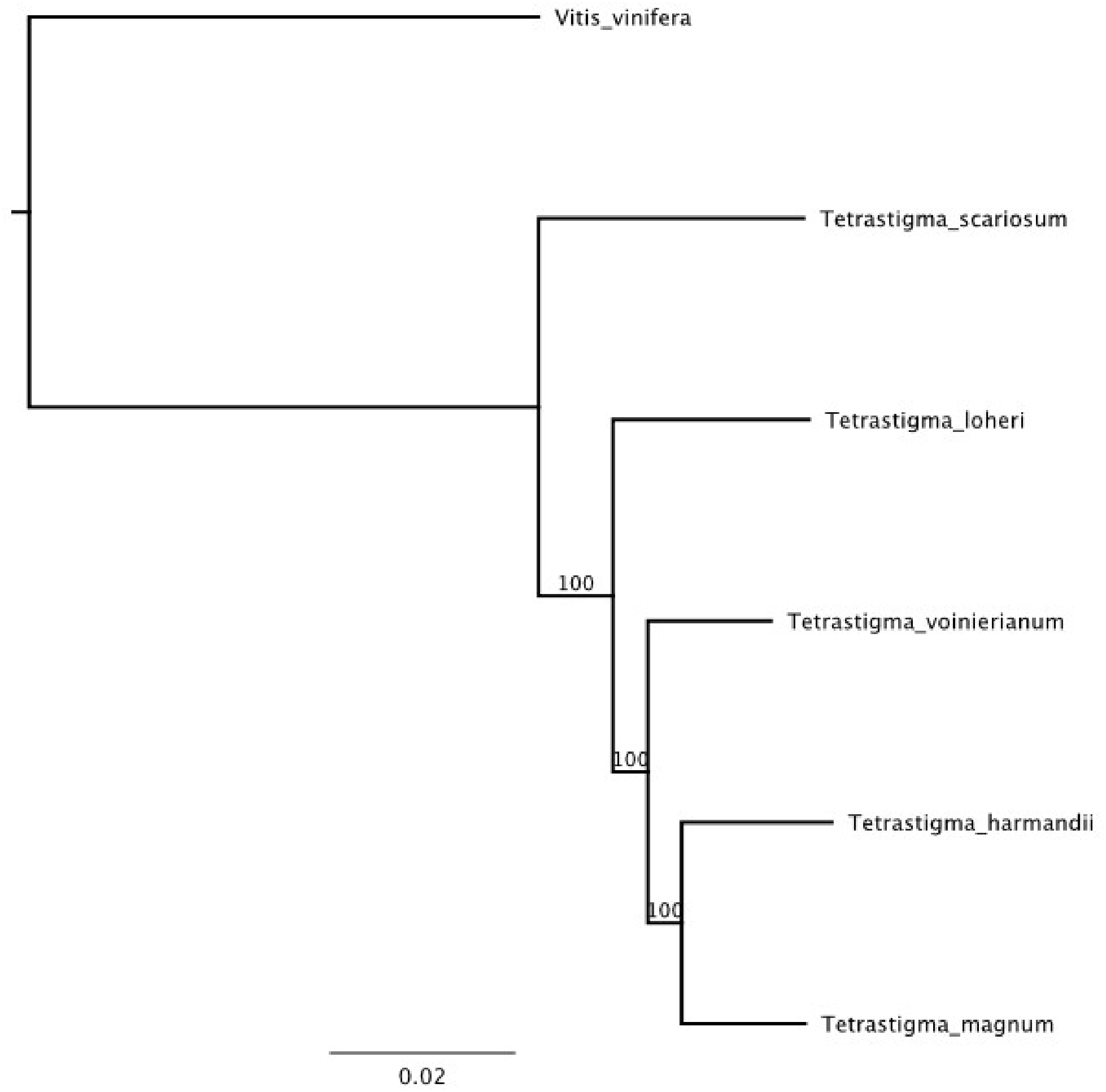
Rooted ortholog-based phylogeny of five *Tetrastigma* species. Maximum-likelihood phylogram inferred from a concatenated supermatrix of BUSCO ortholog protein sequences (MAFFT alignment; IQ-TREE with 1,000 ultrafast bootstrap and SH-aLRT replicates), rooted with *Vitis vinifera* (Vitaceae) as an outgroup. Node labels indicate percent support; the scale bar indicates substitutions per site. Documented *Rafflesia* hosts are *T. harmandii* and *T. magnum*; *T. voinierianum*, *T.* aff. *loheri*, and *T. scariosum* are putative non-hosts. The “100” indicates the percentage of both the boostrap replicates and SH-aLRT replicates.

### *Tetrastigma* species display diverse functional gene enrichment independent of host status

To identify potential functional adaptations and differences between the *Tetrastigma* species, we performed Gene Ontology (GO) enrichment analysis across the five genomes (Figure 3). *T. harmandii* and *T.* aff. *loheri* exhibited remarkably similar enrichment profiles, with 29 shared GO terms showing the same enrichment patterns, particularly in metabolic processes (GO:0008152, GO:0044237) and biosynthetic processes (GO:0009058, GO:1901576). In contrast, *T. magnum* displayed a dramatically opposing pattern, with 36 GO terms enriched in the opposite direction compared to *T. harmandii* and 45 opposite to *T.* aff. *loheri*. Notably, molecular function (GO:0003674) showed the highest variation across species, being not enriched in *T.* aff. *loheri* (−0.87) but highly enriched in *T. magnum* (0.87). Binding-related GO terms showed distinct patterns, with protein binding (GO:0005515) not enriched in *T. harmandii* and *T.* aff. *loheri* but enriched in *T. magnum*. *T. scariosum* and *T. voinierianum* exhibited similarities with 13 shared enrichment patterns, particularly in DNA binding (GO:0003677) and regulation of biosynthetic processes (GO:0009889). Interestingly, cellular component terms related to organelles showed opposing patterns between species pairs, with non-membrane-bounded organelles (GO:0043228, GO:0043232) enriched in *T. harmandii*, *T.* aff. *loheri*, and *T. magnum* but not enriched in both *T. scariosum* and *T. voinierianum* (Figure 3).

**Figure 3:**
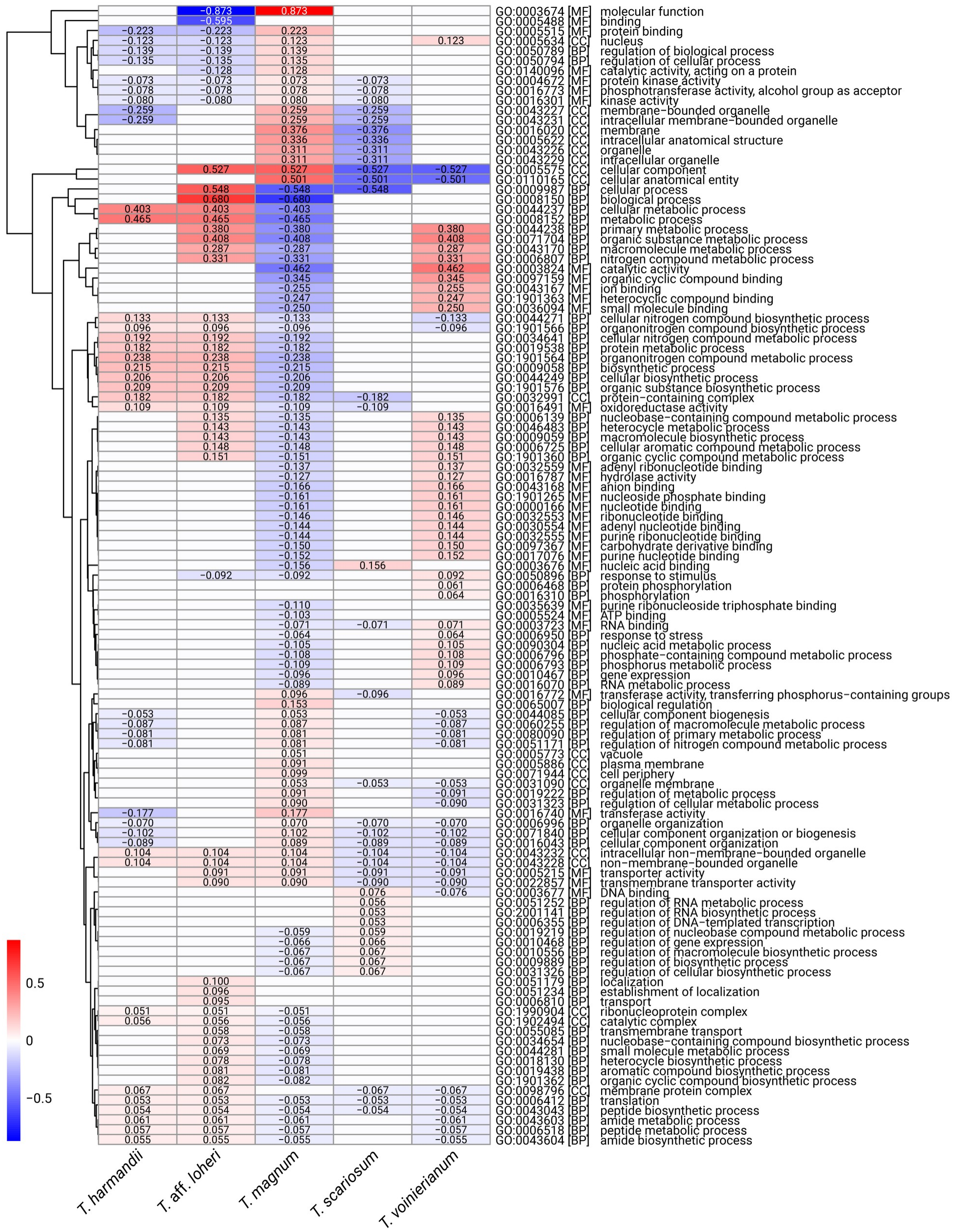
Gene Ontology enrichment analysis across five *Tetrastigma* species. Heatmap showing significantly enriched or depleted GO terms (absolute signed display score ≥ 0.05). Blue indicates underrepresentation and red indicates overrepresentation of GO terms. Each row represents a GO term with its identifier and description, and each column represents a species. Values in cells indicate the signed display score, with empty cells representing non-significant enrichment (|value| < 0.05). Rows are clustered based on enrichment patterns across species using Euclidean distance and complete linkage clustering. GO categories are indicated in square brackets: MF (molecular function), BP (biological process), CC (cellular component).

### Enzyme functions annotated to host- and non-host-specific ortholog groups

To investigate potential metabolic differences between *Tetrastigma* species that host *Rafflesia* parasites and those that do not, we first identified ortholog groups that were present in both documented host species (*T. harmandii* and *T. magnum*) but absent in the three putative non-host taxa(*T.* aff. *loheri*, *T. scariosum*, and *T. voinierianum*), and vice versa. ProteinOrtho recovered 14,834 orthogroups shared by all five species; the EC comparison was based on the 617 orthogroups restricted to the two documented hosts and the 210 restricted to the three putative non-hosts. From these host-specific and non-host-specific ortholog groups, we then identified and compared their associated enzyme commission (EC) numbers. This two-step analysis identified 58 EC numbers restricted to the host-specific ortholog groups and 20 restricted to the non-host-specific ortholog groups (Table 2).

**Table 2:** Enzyme Commission (EC) annotations associated with documented-host and putative-non-host ortholog groups in *Tetrastigma* species. Enzymes are grouped by their presence in either documented host species (*T. harmandii* and *T. magnum*) or putative non-host taxa (*T.* aff. *loheri*, *T. scariosum*, and *T. voinierianum*). For each EC number, the table shows the enzyme name and the number of ortholog-group members carrying that EC annotation.

| **Group** | **EC number** | **EC name** | **Count** |
|---|---|---|---|
| **HOST** | 2.7.9.5 | phosphoglucan, water dikinase | 5 |
|  | 3.4.24.70 | oligopeptidase A | 5 |
|  | 1.1.1.195 | cinnamyl-alcohol dehydrogenase | 4 |
|  | 1.8.1.9 | thioredoxin-disulfide reductase | 4 |
|  | 2.1.1.313 | 25S rRNA (uracil(2634)-N(3))-methyltransferase | 4 |
|  | 2.4.1.198 | phosphatidylinositol N-acetylglucosaminyltransferase | 4 |
|  | 3.1.4.11 | phosphoinositide phospholipase C | 4 |
|  | 3.6.4.12 | DNA helicase | 4 |
|  | 6.1.1.1 | tyrosine--tRNA ligase | 4 |
|  | 5.5.1.4 | inositol-3-phosphate synthase | 3 |
|  | 1.11.1.7 | peroxidase | 2 |
|  | 1.13.11.51 | 9-cis-epoxycarotenoid dioxygenase | 2 |
|  | 1.14.13.39 | nitric-oxide synthase (NADPH) | 2 |
|  | 1.18.1.2 | ferredoxin--NADP(+) reductase | 2 |
|  | 1.8.1.7 | glutathione-disulfide reductase | 2 |
|  | 2.1.1.103 | phosphoethanolamine N-methyltransferase | 2 |
|  | 2.1.2.1 | glycine hydroxymethyltransferase | 2 |
|  | 2.3.1.45 | N-acetylneuraminate 9-O-acetyltransferase | 2 |
|  | 2.3.1.48 | histone acetyltransferase | 2 |
|  | 2.4.1.258 | dolichyl-P-Man:Man5GlcNAc2-PP-dolichol alpha-1,3-mannosyltransferase | 2 |
|  | 2.4.1.324 | 7-deoxyloganetin glucosyltransferase | 2 |
|  | 2.4.2.17 | ATP phosphoribosyltransferase | 2 |
|  | 2.4.2.19 | nicotinate-nucleotide diphosphorylase (carboxylating) | 2 |
|  | 2.4.2.9 | uracil phosphoribosyltransferase | 2 |
|  | 2.6.1.16 | glutamine--fructose-6-phosphate transaminase (isomerizing) | 2 |
|  | 2.7.7.13 | mannose-1-phosphate guanylyltransferase | 2 |
|  | 2.7.7.69 | GDP-L-galactose/GDP-D-glucose: hexose 1-phosphate guanylyltransferase | 2 |
|  | 2.8.4.5 | tRNA (N(6)-L-threonylcarbamoyladenosine(37)-C(2))-methylthiotransferase | 2 |
|  | 3.1.3.48 | protein-tyrosine-phosphatase | 2 |
|  | 3.2.1.4 | cellulase | 2 |
|  | 3.2.1.68 | isoamylase | 2 |
|  | 3.4.16.2 | lysosomal Pro-Xaa carboxypeptidase | 2 |
|  | 3.4.21.89 | signal peptidase I | 2 |
|  | 3.4.23.40 | phytepsin | 2 |
|  | 3.4.24.59 | mitochondrial intermediate peptidase | 2 |
|  | 3.6.1.5 | apyrase | 2 |
|  | 3.6.4.13 | RNA helicase | 2 |
|  | 5.3.1.16 | isomerase | 2 |
|  | 5.5.1.1 | muconate cycloisomerase | 2 |
|  | 6.1.1.12 | aspartate--tRNA ligase | 2 |
|  | 6.1.1.21 | histidine--tRNA ligase | 2 |
|  | 6.1.1.22 | asparagine--tRNA ligase | 2 |
|  | 6.1.1.9 | valine--tRNA ligase | 2 |
|  | 6.5.1.1 | DNA ligase (ATP) | 2 |
|  | 1.1.1.208 | (+)-neomenthol dehydrogenase | 1 |
|  | 1.14.14.1 | unspecific monooxygenase | 1 |
|  | 1.2.1.12 | glyceraldehyde-3-phosphate dehydrogenase (phosphorylating) | 1 |
|  | 1.5.5.1 | electron-transferring-flavoprotein dehydrogenase | 1 |
|  | 2.3.1.179 | beta-ketoacyl-[acyl-carrier-protein] synthase II | 1 |
|  | 2.3.1.91 | sinapoylglucose--choline O-sinapoyltransferase | 1 |
|  | 2.4.2.51 | anthocyanidin 3-O-glucoside 2'''-O-xylosyltransferase | 1 |
|  | 2.5.1.21 | squalene synthase | 1 |
|  | 2.7.1.78 | polynucleotide 5'-hydroxyl-kinase | 1 |
|  | 3.2.1.50 | alpha-N-acetylglucosaminidase | 1 |
|  | 3.4.25.1 | proteasome endopeptidase complex | 1 |
|  | 4.2.2.23 | rhamnogalacturonan endolyase | 1 |
|  | 4.4.1.14 | 1-aminocyclopropane-1-carboxylate synthase | 1 |
|  | 5.3.1.1 | triose-phosphate isomerase | 1 |
| **PUTATIVE NON-HOST** | 2.4.1.218 | hydroquinone glucosyltransferase (arbutin synthase) | 9 |
|  | 1.14.11.7 | procollagen-proline 3-dioxygenase | 3 |
|  | 2.3.2.24 | (E3-independent) E2 ubiquitin-conjugating enzyme | 3 |
|  | 2.7.12.2 | mitogen-activated protein kinase kinase | 3 |
|  | 3.1.1.11 | pectinesterase | 3 |
|  | 3.1.3.16 | protein-serine/threonine phosphatase | 3 |
|  | 4.1.1.15 | glutamate decarboxylase | 3 |
|  | 2.4.1.115 | anthocyanidin 3-O-glucosyltransferase | 2 |
|  | 2.6.1.85 | aminodeoxychorismate synthase | 2 |
|  | 3.5.1.1 | asparaginase | 2 |
|  | 3.5.3.11 | agmatinase | 2 |
|  | 1.14.14.96 | 5-O-(4-coumaroyl)-D-quinate 3'-monooxygenase | 1 |
|  | 2.1.1.37 | DNA (cytosine-5-)-methyltransferase | 1 |
|  | 2.3.1.133 | shikimate O-hydroxycinnamoyltransferase | 1 |
|  | 2.4.1.13 | sucrose synthase | 1 |
|  | 2.7.1.107 | diacylglycerol kinase (ATP) | 1 |
|  | 3.5.1.104 | peptidoglycan-N-acetylglucosamine deacetylase | 1 |
|  | 3.5.1.4 | amidase | 1 |
|  | 4.1.2.13 | fructose-bisphosphate aldolase | 1 |
|  | 4.2.3.75 | (-)-germacrene D synthase | 1 |

As this comparison is based on ortholog groups restricted to the documented hosts or to the putative non-hosts, the counts reflect ortholog-group membership rather than genome-wide presence or absence of the corresponding functions. The host-associated ortholog groups included annotations linked to carbon and energy metabolism, redox regulation, membrane signaling, and protein processing (Table 2). The most frequently represented annotations were phosphoglucan, water dikinase (EC 2.7.9.5) and oligopeptidase A (EC 3.4.24.70), each occurring in five orthogroup members. Cinnamyl-alcohol dehydrogenase (EC 1.1.1.195), thioredoxin-disulfide reductase (EC 1.8.1.9), phosphatidylinositol N-acetylglucosaminyltransferase (EC 2.4.1.198), and phosphoinositide phospholipase C (EC 3.1.4.11) each occurred in four orthogroup members. Host-associated orthogroups also contained annotations for ribulose-bisphosphate carboxylase (EC 4.1.1.39) and glyceraldehyde-3-phosphate dehydrogenase (EC 1.2.1.12). Because Rubisco is essential to photosynthesis in all five species, its restriction to host-associated orthogroups in this analysis likely reflects orthogroup splitting, paralogy, or annotation artifacts rather than a genuine difference in gene presence (see Discussion).

In contrast, putative-non-host-associated ortholog groups included annotations linked to glycosylation, phenolic metabolism, cell-wall modification, and defense-associated signaling. Hydroquinone glucosyltransferase (EC 2.4.1.218) was the most frequently represented annotation, occurring in nine orthogroup members. Other recurrent annotations included procollagen-proline 3-dioxygenase (EC 1.14.11.7), pectinesterase (EC 3.1.1.11), and mitogen-activated protein kinase kinase (EC 2.7.12.2), each occurring in three orthogroup members. The putative-non-host-associated set also contained annotations for anthocyanidin 3-O-glucosyltransferase (EC 2.4.1.115) and (-)-germacrene D synthase (EC 4.2.3.75), among others. These automated assignments are treated as candidate functional annotations rather than validated enzyme activities (see Discussion).

## Discussion

In this study, we present a comparative genomic analysis of five *Tetrastigma* species that differ in their observed associations with *Rafflesia speciosa,* identifying candidate genomic features that may be associated with host compatibility. The substantial variation in assembly size (1.54-2.46 Gb) and protein-coding gene number (38,898-56,233) across the sequenced *Tetrastigma* species suggests considerable genomic plasticity within the genus.

Comparative analysis of the five *Tetrastigma* genomes revealed extensive conservation of both genome organization and core gene content, but no obvious genome-wide pattern associated with known *Rafflesia speciosa* host status. All pairwise comparisons recovered large numbers of alignment links, and BUSCO completeness was consistently high across species, indicating that the assemblies captured broadly comparable and highly conserved portions of their genomes. Nevertheless, the abundance of detectable alignment links varied among species pairs, with *T. voinierianum* consistently showing the highest values and *T. scariosum* among the lowest. These differences may reflect lineage-specific variation in genome organization, although alignment-link counts are also sensitive to assembly contiguity, annotation quality, and the parameters used for sequence alignment and therefore should not be interpreted as direct measures of evolutionary divergence.

The BUSCO analysis similarly indicates a highly conserved core gene complement across *Tetrastigma*. Nearly 2,000 complete BUSCOs were shared among all five genomes, whereas relatively few were restricted to particular subsets of species or to individual genomes. Thus, differences in susceptibility to *Rafflesia* do not appear to coincide with major differences in conserved gene content. *Tetrastigma voinierianum* showed a modestly higher proportion of duplicated BUSCOs than the other species; however, this could reflect biological duplication or assembly-related redundancy and should therefore be interpreted cautiously.

Most importantly, known *Rafflesia speciosa* hosts such as *T. harmandii* and *T. magnum* were not distinguished from putative non-host taxa by either overall sequence conservation or BUSCO composition. Given the limited number of species examined, this pattern should not be interpreted as a formal test of genomic correlates of host susceptibility. Moreover, because the sampled species are phylogenetically non-independent, orthogroups shared within either comparison group could reflect shared ancestry rather than a causal association with host status; we therefore treat these patterns as candidate rather than statistically supported correlates of susceptibility. Thus, the host and putative non-host genomes are broadly similar overall, suggesting that the ability of *R. speciosa* to infect certain *Tetrastigma* species may depend on a smaller set of specific genes or pathways rather than major differences across the genome.

The rooted phylogeny (Figure 2) sharpens this point. The two documented hosts, *T. harmandii* and *T. magnum*, are resolved as sister taxa, the most closely related pair among the five species sampled, so orthogroups shared uniquely by the two hosts (Table 2) remain equally consistent with shared descent from their most recent common ancestor as with a causal link to host compatibility. By contrast, the three putative non-hosts are not monophyletic: *T. voinierianum* is resolved as the immediate sister lineage to the host clade, while *T.* aff. *loheri* and *T. scariosum* diverge successively outside it. Because non-host status is scattered across the tree rather than confined to a single clade, orthogroups shared uniquely among the three putative non-hosts are less readily explained by shared ancestry alone, and so reduce, but do not eliminate, the possibility that these shared orthogroups reflect phylogenetic history rather than host status. The close phylogenetic proximity of *T. voinierianum*, a putative non-host, to the two confirmed hosts is notable in its own right: despite being their nearest relative among the sampled non-hosts, *T. voinierianum* shows no documented *Rafflesia* association, which is consistent with the view developed throughout this Discussion that host compatibility does not simply track overall genomic relatedness.

This interpretation is consistent with the highly intimate nature of the *Rafflesia-Tetrastigma* interaction. Following entry into host tissues, *Rafflesia* develops as an endophyte embedded within the host vascular system and must evade or modulate host defenses while establishing sustained physiological connectivity (Wicaksono et al. 2020; Bürger et al. 2026). Such compatibility may therefore depend on a relatively restricted set of molecular interactions rather than broad genomic divergence among host species. The extensive genomic conservation observed here provides an important comparative framework for identifying these finer-scale determinants of susceptibility. Integrating comparative genomics with transcriptomic, metabolomic, and microbiome data should help distinguish phylogenetically conserved genomic features from molecular traits specifically associated with permissiveness or resistance to *Rafflesia* infection.

A notable finding is the contrasting GO term enrichment patterns between the two host species, with *T. magnum* showing 36 oppositely enriched terms compared to *T. harmandii*. Rather than revealing a single shared host genomic profile, these results suggest that susceptibility to *Rafflesia speciosa* may not depend on one conserved molecular signature. Instead, host compatibility may arise through different genomic or physiological routes in different *Tetrastigma* lineages. Conversely, the shared enrichment patterns in DNA binding and biosynthetic processes between the putative non-host taxa *T. scariosum* and *T. voinierianum* may reflect common features of putative non-host lineages, although broader sampling and functional validation are needed to determine whether these patterns are consistently associated with non-host status. We also note that GO significance was calculated relative to a background pooled across all five genomes, while the heatmap values are signed visualization scores rather than enrichment effect sizes.

The EC annotation analysis (Table 2) provides additional evidence for candidate differences in metabolic potential between known host and putative non-host *Tetrastigma* species. Host-associated ortholog groups were characterized by enzymes linked to carbon mobilization, energy metabolism, membrane signaling, redox regulation, and protein processing. For example, phosphoglucan, water dikinase (EC 2.7.9.5), which phosphorylates starch granules to initiate their degradation, was among the most represented host-associated annotations together with glyceraldehyde-3-phosphate dehydrogenase (EC 1.2.1.12), which is directly involved in ATP production (Arnon et al. 1954). This pattern is consistent with the hypothesis that compatible hosts may have greater capacity for mobilizing stored carbohydrates, potentially increasing the availability of soluble carbon resources during parasite establishment or development. The occurrence of multiple host-associated orthogroup members annotated with membrane-related enzymes such as phosphatidylinositol N-acetylglucosaminyltransferase (EC 2.4.1.198), which catalyzes the first step in GPI anchor biosynthesis (Masterson et al. 1989), and phosphoinositide phospholipase C (EC 3.1.4.11), involved in plant stress responses, growth, and membrane remodeling (Irvine et al. 1980), is consistent with candidate roles in host-parasite interface formation, membrane remodeling, or signaling, although these annotations do not establish enzyme activity and their roles in *Rafflesia* infection remain to be directly tested. Additionally, multiple host-associated orthogroup members were annotated as oligopeptidase A (EC 3.4.24.70), which hydrolyzes internal peptide bonds in short peptides (Vimr et al. 1983), a pattern that identifies protein turnover as a candidate process for further testing rather than demonstrating enhanced turnover in host tissues.

Putative-non-host-associated ortholog groups included annotations related to glycosylation, phenolic metabolism, cell-wall modification, and defense signaling. The most frequent was hydroquinone glucosyltransferase (EC 2.4.1.218), represented by nine orthogroup members. In other plants, related enzymes participate in phenolic glycoside and arbutin biosynthesis, although the substrate specificity of the *Tetrastigma* proteins has not been confirmed (Arend et al. 2000; Kuzniak et al. 2015; Ma et al. 2019). Other putative-non-host-associated annotations included pectinesterase (EC 3.1.1.11), mitogen-activated protein kinase kinase (EC 2.7.12.2), and anthocyanidin 3-O-glucosyltransferase (EC 2.4.1.115), which are broadly consistent with roles in cell-wall modification, defense signaling, and secondary metabolism (Micheli 2001; Asai et al. 2002; Ford et al. 1998). The latter may also be relevant to the red-stemmed phenotype of *T.* aff. *loheri*, although this association remains speculative.

These enzyme assignments are based on automated EC and eggNOG annotations and should therefore be interpreted cautiously. They do not establish substrate specificity, pathway activity, or genomic copy number. In particular, the annotation of procollagen-proline 3-dioxygenase (EC 1.14.11.7) is problematic because plants do not produce collagen and may instead represent a related prolyl-hydroxylase involved in plant cell-wall proteins. Likewise, the apparent restriction of Rubisco to host-associated orthogroups almost certainly reflects orthogroup splitting, paralogy, or annotation artifacts rather than true absence from putative non-host genomes. We therefore treat these enzyme-level patterns as hypotheses for further sequence verification, expression analysis, and biochemical testing rather than established functional differences between host and putative non-host taxa.

The EC-occurrence patterns described above are broadly consistent with metabolomic and microbiome profiles previously reported for *Rafflesia-Tetrastigma* interactions. Host *Tetrastigma* species showed genomic potential for carbon mobilization, energy metabolism, membrane remodeling, and protein turnover, paralleling metabolomic evidence that *Rafflesia* buds and host tissues share docosenamide, a fatty acid amide absent from non-host species and potentially associated with symbiotic interactions (Molina et al. 2025). Infected host tissues also show enrichment of organic acids such as citric and malic acid, together with hormone- and defense-associated phenylpropanoid and flavonoid metabolites, consistent with elevated energy demand, signaling, and host tissue remodeling during *Rafflesia* infection (Molina et al. 2026a). In contrast, the non-host genomic profile, characterized by hydroquinone glucosyltransferase, pectinesterase, MAPK signaling components, and anthocyanin-related enzymes, agrees with metabolomic evidence that non-host *Tetrastigma* species accumulate coumarins, stilbenoids, proanthocyanidins, phenylpropanoids, and other defense-associated metabolites (Molina et al. 2025; Molina et al. 2026a). Thus, the genomic and metabolomic datasets converge on a model in which compatible hosts may provide a more metabolically permissive environment for *Rafflesia speciosa* establishment, whereas putative non-hosts maintain a more chemically defended state. However, because the number of ortholog-group members annotated with a given EC number reflects genomic potential rather than measured expression or enzyme activity, these associations should be interpreted as testable hypotheses requiring validation, including through transcriptomics, enzyme assays, and targeted metabolite quantification.

Together, these comparative genomic analyses identified candidate pathways that may contribute to *Rafflesia speciosa* host compatibility. Documented host *Tetrastigma* species contained host-associated orthogroups annotated with functions related to carbon and energy metabolism, membrane-associated processes, and protein turnover, whereas putative non-host taxa shared orthogroups associated with secondary metabolism, cell-wall processes, and defense-related signaling. These associations require validation through transcriptomics, enzyme assays, targeted metabolomics, and controlled inoculation or grafting experiments. If validated, these candidate genomic features could eventually help prioritize *Tetrastigma* accessions for ex situ propagation.

## Materials and Methods

### Sample collection

For each *Tetrastigma* species, 3-5 leaflets were collected from living accessions maintained at the U.S. Botanic Garden (USBG, Washington, DC). Fresh leaflets were placed between moist paper towels, sealed in zip-lock bags to prevent desiccation, and shipped overnight to the Salk Institute for downstream analysis.

### Genomic DNA isolation

Genomic DNA was isolated using the Nanobind plant nuclei kit (Pacific Biosciences, Menlo Park, California). Between 5 and 30 micrograms of genomic DNA was isolated from 3-5 leaflets from an individual plant of each species.

### Genome sequencing and assembly

Genomic DNA was first quantified on a Qubit 3.0 and sized using a Genomic ScreenTape on an Agilent TapeStation 4200. Samples meeting QC guidelines (50% >30 kb) were selected for library preparation. DNA was sheared using a Covaris g-Tube and centrifuged at 2,750 rpm in an Eppendorf 5430R to target 13-20 kb fragments. The DNA underwent four full passes prior to cleanup with SMRTbell cleanup beads. This purified DNA was then used to generate SMRTbell libraries using the Pacific Biosciences SMRTbell 3.0 kit following manufacturer’s protocol. Libraries were size-selected using 35% Ampure PB beads to remove fragments <5 kb. Final libraries were quantified using a Qubit 3.0 and sized using an Agilent Femto Pulse with a Genomic DNA 165 kb kit. Libraries were loaded onto the PacBio Revio at a targeted loading concentration of 200-300 pM per sample. HiFi reads were generated on the PacBio Revio system using 25m SMRT cells in 30-hour sequencing runs, with base calling and quality filtering performed on-instrument using SMRT Link v13.0.0 and CCS v8.0.0 (Pacific Biosciences). Sequencing was conducted on the PacBio Revio system for 30 hours per sample. The raw HiFi reads were assembled into contigs using Hifiasm v0.24.0 (Cheng et al. 2021). All downstream analyses used the hifiasm primary contig assembly. Default parameters were used for the assembly, and quality control metrics were calculated using assembly-stats v1.0.1 (Sanger Pathogen 2016). No scaffolding was performed, so contig and scaffold metrics are identical. For *Tetrastigma harmandii*, a single run yielded 103.84 Gb of HiFi reads with a median read quality of Q37. The HiFi reads had a mean length of 12,306 bp and a median length of 12,042 bp. From the sequencing run, 8,708,198 ZMWs passed filters (45.01% of input), resulting in 8,437,658 HiFi reads. Of the total bases sequenced, 94.6% (98.20 Gb) had quality scores ≥Q30. The coverage depth was 26x. For *Tetrastigma* aff. *loheri* (red phenotype), a single run yielded 110.23 Gb of HiFi reads with a median read quality of Q39. The HiFi reads had a mean length of 11,718 bp and a median length of 11,537 bp. From the sequencing run, 9,629,421 ZMWs passed filters (50.59% of input), resulting in 9,406,399 HiFi reads. Of the total bases sequenced, 96.0% (105.78 Gb) had quality scores ≥Q30. The coverage depth was 37x. For *Tetrastigma magnum*, two runs yielded a combined total of 217.81 Gb of HiFi reads with a median read quality of Q34. The HiFi reads had a mean length of 16,797 bp and a median length of 15,822 bp (averaged from the two runs). From the sequencing runs, 13,494,375 ZMWs passed filters (35.12% of input), resulting in 12,967,644 HiFi reads. Of the total bases sequenced, 91.5% (199.23 Gb) had quality scores ≥Q30. The coverage depth was 48x. For *Tetrastigma scariosum*, a single run yielded 78.39 Gb of HiFi reads with a median read quality of Q36. The HiFi reads had a mean length of 15,036 bp and a median length of 11,853 bp. From the sequencing run, 5,345,132 ZMWs passed filters (33.79% of input), resulting in 5,213,615 HiFi reads. Of the total bases sequenced, 92.6% (72.62 Gb) had quality scores ≥Q30. The coverage depth was 24x.

For *Tetrastigma voinierianum*, a single run yielded 109.89 Gb of HiFi reads with a median read quality of Q37. The HiFi reads had a mean length of 12,735 bp and a median length of 12,248 bp. From the sequencing run, 8,880,342 ZMWs passed filters (47.66% of input), resulting in 8,628,753 HiFi reads. Of the total bases sequenced, 95.0% (104.35 Gb) had quality scores ≥Q30. The coverage depth was 24x.

### Decontamination

Assembled contigs were screened for contamination using NCBI FCS-GX v0.5.5 (Astashyn et al. 2024)(database build 2023-01-24) with taxonomic division set to plants. Contigs identified as foreign contamination were excluded from the final assemblies.

### Genome profiling

K-mer frequency histograms were analyzed with GenomeScope v2.0 (Ranallo-Benavidez et al. 2020) to estimate genome size, heterozygosity, and repeat content.

### Gene prediction and annotation

*Tetrastigma* gene prediction was performed using Helixer v0.3.4 (Stiehler et al. 2021) and functional annotation was done using InterProScan v5.59-91.0 (Jones et al. 2014) and EggNOG-mapper v2.1.12 (Cantalapiedra et al. 2021).

### BUSCO assessment, analysis of missing genes, and ortholog-based phylogenetic

Completeness of the predicted proteomes was assessed using BUSCO v4.1.2 (Manni et al. 2021) in protein mode against the eudicots_odb10 lineage dataset. To identify shared patterns of gene loss, missing BUSCO groups were extracted from the BUSCO output files and analyzed for overlaps between species using the R package VennDiagram (Chen 2022). The BUSCO orthologous protein sequences were renamed and grouped for alignment using a Python script. The ortholog protein sequence alignment was done using MAFFT v7.526 (Katoh et al. 2009; Katoh and Standley 2013). The aligned sequences were concatenated using another Python script into a supermatrix consisting of the five species. The scripts were constructed and edited with AI assistance (ChatGPT 5.5; OpenAI, USA) and are stored in Zenodo (see Data Availability). The supermatrix of the aligned sequences of all five species was used to construct a phylogenetic tree using IQTREE v3.1.2 (Wong et al. 2026) with an ultra bootstrap (Hoang et al. 2018) parameter of 1000 and Shimodaira-Hasegawa-like approximate likelihood-ratio test (SH-alrt) (Guindon et al. 2010) parameter of 1000 to generate a consensus tree. To root this phylogeny, BUSCO protein predictions for Vitis vinifera (Vitaceae) were incorporated as an outgroup alongside the five Tetrastigma taxa. Orthologous protein sequences for all six taxa were prepared and grouped for alignment using a custom Python script (1_prepare_tetrastigma_busco_mafft.py; Zenodo, see Data Availability), aligned with MAFFT v7.526 (Katoh et al. 2009; Katoh and Standley 2013), and concatenated into a partitioned supermatrix, with one partition per BUSCO locus, using a second custom script (2_concatenate_busco_alignments.py). The partitioned supermatrix was analyzed in IQ-TREE v3.1.2 (Wong et al. 2026) using ModelFinder with partition merging (-m MFP+MERGE) for substitution-model and partition-scheme selection (Chernomor et al. 2016; Kalyaanamoorthy et al. 2017), with 1,000 ultrafast bootstrap (Hoang et al. 2018) and 1,000 SH-aLRT (Guindon et al. 2010) replicates, and rooting the tree on *Vitis vinifera*. The UpSet plot of the single copy orthologs of the *Tetrastigma* were generated via Python script (fig_BUSCO_UpSet_Tetrastigma_editable.py).

### Whole-genome alignment

Genome-wide alignments were performed using minimap2 v2.28 (Li 2021) with default parameters to identify aligned regions between species pairs. The resulting alignments were converted to Circos links format and a quantitative representation of shared alignable sequence was generated as a heatmap using R packages ggplot2 (Wickham 2016), reshape2 (Wickham 2007), and viridis (Garnier et al. 2023).

### GO term analysis

GO term enrichment was performed with funannotate compare v1.8.16 (Palmer and Stajich 2023), which runs goatools (Klopfenstein et al. 2018). For each species, the GO terms of its predicted proteome were tested for over- and under-representation against the pooled GO annotations of all five genomes (the combined background population) using Fisher’s exact test with Benjamini-Hochberg FDR correction (FDR < 0.05). For visualization, each FDR-significant term was assigned a signed display score equal to its frequency in the combined population (ratio in population), taken as positive for over-represented and negative for under-represented terms; this score is not an enrichment effect size. The resulting signed display scores were filtered to retain terms with absolute values ≥ 0.05. The filtered dataset was visualized as a heatmap using R packages dplyr (Wickham et al. 2023a), pheatmap (Kolde 2019), and tidyr (Wickham et al. 2023b), with hierarchical clustering of GO terms based on Euclidean distances and the complete linkage method.

### Comparative Analysis of Enzyme Content

Protein orthology analysis was performed using ProteinOrtho6 implemented in Funannotate v1.8.16 (Palmer and Stajich 2023). The ProteinOrtho output was processed using R v4.2.0 with tidyverse v1.3.2 to create two subsets: ortholog groups present in both documented host species (*T. harmandii* and *T. magnum*) but absent in the three putative non-host taxa, and groups present in all three putative non-host taxa (*T.* aff. *loheri*, *T. scariosum*, and *T. voinierianum*) but absent from the documented hosts. Gene IDs from each subset were cross-referenced with species-specific annotation files from theFunannotate v1.8.16 annotation output to obtain associated EC numbers. EC numbers present in both subsets were removed to identify those unique to each group, and the occurrence of each remaining EC number within ortholog groups was counted, and enzyme nomenclature was added using a lookup table from the Enzyme Commission database.

## Data Availability

The genome sequences, gene models, and annotations of *Tetrastigma harmandii*, *Tetrastigma* aff. *loheri*, *Tetrastigma magnum*, *Tetrastigma scariosum*, and *Tetrastigma voinierianum* have been deposited in the NCBI GenBank under BioProject PRJNA1255605, with the assemblies now available in NCBI Genome under GenBank IDs GCA_056579065.1, GCA_056579005.1, GCA_056578985.1, GCA_056578965.1, and GCA_056578945.1, respectively. The BUSCO supermatrix prepper for ortholog protein sequences renaming and grouping for alignment was stored in Zenodo (https://doi.org/10.5281/zenodo.22063554) and was inspired by scripts from the other project made by one of the authors (A.W.) on GitHub, BUSCO Supermatrix Helper (https://github.com/adhitwicaksono/busco-supermatrix-helper).

## Supporting information

Supplementary Information (Figure S1 and analysis pipeline)

## Acknowledgments

We would like to thank the Stem Cell Genomics Core at the Sanford Stem Cell Institute for providing sequencing services, and Mick Erickson and Stephen Jones of the U.S. Botanic Garden for growing and providing *Tetrastigma* leaf material.

## Author Contributions

M.B. and C.F.S. conceptualized the genomic analyses. C.F.S. developed the genomic analysis pipeline. M.B. conducted the experiments, and M.B. and C.F.S. analyzed the data. All authors contributed to writing the manuscript.

