## Supplementary Information (Figure S1 and analysis pipeline) for "Comparative genomics of five *Tetrastigma* species provides insights into genomic variation associated with *Rafflesia speciosa* host status"

### Supplement

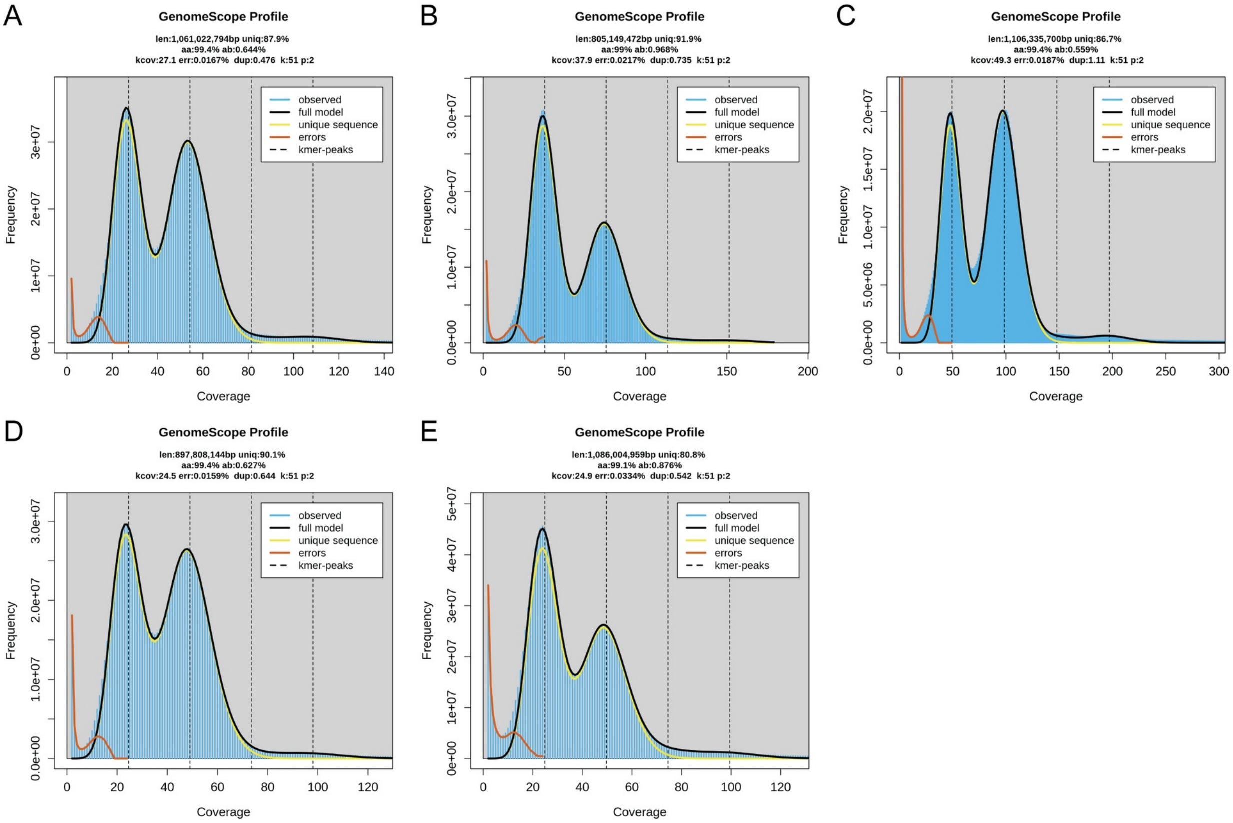


**Supplementary Figure 1: GenomeScope2 k-mer profiles of the five *Tetrastigma* genomes.** Profiles were generated from 51-mer count histograms of the PacBio HiFi reads in GenomeScope2. In each panel, the observed k-mer frequency distribution (blue histogram) is shown together with the fitted full model (black), the unique-sequence component (yellow), and the error k-mers (red); dashed vertical lines mark the estimated k-mer coverage peaks. The x-axis gives k-mer coverage (multiplicity) and the y-axis the frequency of distinct k-mers. In all five species the profile is bimodal, with a heterozygous peak at approximately half the coverage of the homozygous peak, as expected for diploid genomes. The statistics above each plot report the estimated haploid genome length (len), the proportion of unique, non-repetitive sequence (uniq), the modeled homozygosity (aa) and heterozygosity (ab), the mean k-mer coverage (kcov), the sequencing error rate (err), the read duplication rate (dup), the k-mer size ($k = 51$), and the ploidy ($p = 2$). Panels are arranged in alphabetical order of species: **(A)** *T. harmandii*, **(B)** *T.* aff. *loheri*, **(C)** *T. magnum*, **(D)** *T. scariosum*, and **(E)** *T. voinierianum*.

**Scripts**

```bash
#!/bin/bash

#===============================================================================
# GENOME ASSEMBLY AND ANNOTATION PIPELINE
# For PacBio HiFi data using Hifiasm, FCS-GX, Helixer, and Funannotate
#===============================================================================

# Set species name and sample ID (modify these for each run)
SPECIES="Species_name"
SAMPLE_ID="sample001"
THREADS=32

#===============================================================================
# STEP 1: CONVERT BAM TO FASTQ
# Convert PacBio HiFi BAM files to FASTQ format
#===============================================================================

bam2fastq -o ${SPECIES}_${SAMPLE_ID} input.hifi_reads.bam

#===============================================================================
# STEP 2: GENOME ASSEMBLY WITH HIFIASM
# Assemble HiFi reads into contigs using Hifiasm
# --primary: output primary contigs only
# --write-ec: write error-corrected reads (for downstream k-mer analysis)
#===============================================================================

hifiasm -o ${SPECIES}_${SAMPLE_ID} \
  --primary \
  --write-ec \
  -t ${THREADS} \
  ${SPECIES}_${SAMPLE_ID}.fastq.gz

#===============================================================================
# STEP 3: CONVERT GFA TO FASTA AND CALCULATE ASSEMBLY STATISTICS
#===============================================================================

gfatools gfa2fa ${SPECIES}_${SAMPLE_ID}.p_ctg.gfa > ${SPECIES}_${SAMPLE_ID}.p_ctg.fasta

assembly-stats ${SPECIES}_${SAMPLE_ID}.p_ctg.fasta
```

```
#===============================================================================
# STEP 4: GENOME SIZE ESTIMATION
# K-mer analysis on error-corrected reads from Hifiasm
#===============================================================================

# Count k-mers using Jellyfish on error-corrected reads
jellyfish count \
  -C -m 21 -s 10000000 \
  -t ${THREADS} \
  -o ${SPECIES}_${SAMPLE_ID}_reads.jf \
  ${SPECIES}_${SAMPLE_ID}.ec.fa

jellyfish histo \
  -t ${THREADS} \
  ${SPECIES}_${SAMPLE_ID}_reads.jf > ${SPECIES}_${SAMPLE_ID}.histo

# GenomeScope
genomescope2 \
  -i ${SPECIES}_${SAMPLE_ID}.histo \
  -o ${SPECIES}_${SAMPLE_ID}_genomescope \
  -k 21 \
  -p 2

# Smudgeplot
L=$(smudgeplot.py cutoff ${SPECIES}_${SAMPLE_ID}.histo L)
U=$(smudgeplot.py cutoff ${SPECIES}_${SAMPLE_ID}.histo U)

jellyfish dump -c -L $L -U $U ${SPECIES}_${SAMPLE_ID}_reads.jf | \
  smudgeplot.py hetkmers -o ${SPECIES}_${SAMPLE_ID}_kmer_pairs

smudgeplot.py plot \
  ${SPECIES}_${SAMPLE_ID}_kmer_pairs_coverages.tsv \
  -o ${SPECIES}_${SAMPLE_ID}_smudgeplot

#===============================================================================
# STEP 5: CONTAMINATION SCREENING WITH FCS-GX
# Screen assembled contigs for foreign contamination
#===============================================================================

run_gx.py \
  --fasta ${SPECIES}_${SAMPLE_ID}.p_ctg.fasta \
  --out-dir ./fcs_out/ \
  --gx-db /path/to/FCS_db \
  --tax-id <TAX_ID>

#===============================================================================
```

```
# STEP 6: REMOVE CONTAMINATED CONTIGS AND SORT BY SIZE
#===============================================================================

# Extract contaminated contig IDs from FCS report
grep -v "^#" ./fcs_out/*.fcs_gx_report.txt | \
  awk '{print $1}' > contigs_to_remove.txt

# Remove contaminated contigs
seqkit grep -v -f contigs_to_remove.txt ${SPECIES}_${SAMPLE_ID}.p_ctg.fasta > ${SPECIES}_${SAMPLE_ID}.p_ctg_decontam.fasta

# Sort contigs by size (largest first) and rename sequentially
seqkit sort -l -r ${SPECIES}_${SAMPLE_ID}.p_ctg_decontam.fasta | \
  seqkit replace -p .+ -r "ptg{nr}l" --nr-width 6 > ${SPECIES}_${SAMPLE_ID}.p_ctg_final.fasta

#===============================================================================
# STEP 7: GENE PREDICTION WITH HELIXER
# Helixer was run via the Helixer web server (https://www.plabipd.de/helixer_main.html)
# using the land_plant model (v0.3.4), which returned a GFF3 file
#===============================================================================

# Extract protein and CDS sequences from Helixer GFF3
gffread ${SPECIES}_${SAMPLE_ID}_helixer.gff3 \
  -g ${SPECIES}_${SAMPLE_ID}.p_ctg_final.fasta \
  -y ${SPECIES}_${SAMPLE_ID}_proteins.fasta

gffread ${SPECIES}_${SAMPLE_ID}_helixer.gff3 \
  -g ${SPECIES}_${SAMPLE_ID}.p_ctg_final.fasta \
  -x ${SPECIES}_${SAMPLE_ID}_cds.fasta

#===============================================================================
# STEP 8: FUNCTIONAL ANNOTATION
#===============================================================================

# InterProScan
funannotate iprscan \
  -i ${SPECIES}_${SAMPLE_ID}_proteins.fasta \
  -m local \
  -o ${SPECIES}_${SAMPLE_ID}_iprscan.xml

# eggNOG-mapper
emapper.py \
  -i ${SPECIES}_${SAMPLE_ID}_proteins.fasta \
  --output ${SPECIES}_${SAMPLE_ID}_eggnog \
  -m diamond \
  --cpu ${THREADS}
```

```bash
# Combine annotations with Funannotate
funannotate annotate \
  --gff ${SPECIES}_${SAMPLE_ID}_helixer.gff3 \
  --fasta ${SPECIES}_${SAMPLE_ID}.p_ctg_final.fasta \
  --species "${SPECIES/_/ }" \
  -o ${SPECIES}_${SAMPLE_ID}_funannotate_out \
  --eggnog ${SPECIES}_${SAMPLE_ID}_eggnog.emapper.annotations \
  --iprscan ${SPECIES}_${SAMPLE_ID}_iprscan.xml \
  --busco_db eudicots \
  --cpus ${THREADS}

#===============================================================================
# STEP 9: BUSCO COMPLETENESS ASSESSMENT
#===============================================================================

# Protein mode (annotation completeness)
busco \
  -i ${SPECIES}_${SAMPLE_ID}_proteins.fasta \
  -o ${SPECIES}_${SAMPLE_ID}_busco_protein \
  -m protein \
  -l eudicotyledons_odb10 \
  -c ${THREADS}
```
